# Three-Stage *in vitro* Approach to Screen Phage Efficacy across Surface-associated Growth States for Clinically Relevant *Klebsiella pneumoniae*

**DOI:** 10.64898/2026.11.30.769686

**Authors:** Zhanybek Selpiev, Thea Brunsch, Hannah Mahl, Sebastian Leptihn, Belinda Loh

## Abstract

Bacteriophages are increasingly explored as alternatives to antibiotics, yet their selection typically relies on *in vitro* assays using planktonic bacteria in an early growth phase, which may not reflect infection-relevant conditions. Many clinically relevant infections involve established, surface-associated, bacterial populations that produce a matrix, and phage efficacy may vary across diverse growth conditions. We developed a simple, robust, multi-step *in vitro* pipeline to evaluate bacteriophage activity across planktonic and biofilm-like growth states of *Klebsiella pneumoniae*. A collection of 81 phages was systematically tested against planktonic cells, early surface-associated growth and pre-incubated, slime-producing lawns. While all 81 phages exhibit lytic activity under planktonic conditions, only 35 of 81 (43%) retain activity across all three stages. This stepwise screening therefore reduced the number of candidate phages by more than half prior to downstream testing. Additional assessment in plastic surface-based biofilm assays shows heterogeneous and modest effects, with no clear separation between phage groups defined by our agar-based pipeline.

Together these findings indicate that assays based on planktonic, early-growth-phase bacteria capture only part of the phage activity relevant to surface-associated growth, and support the incorporation of biofilm-like growth states into early-stage phage characterisation.

## Introduction

Antimicrobial resistance (AMR) is rapidly eroding the effectiveness of standard therapies, prompting renewed interest in alternative antimicrobials. Among them are bacteriophages, viruses that can selectively infect and kill clinical bacterial pathogens (*Global burden of bacterial antimicrobial resistance in 2019: a systematic analysis*, 2022; Strathdee et al., 2023). This has catalyzed global efforts to isolate and characterize novel phages. However, this surge in discovery, while promising, faces a critical translational bottleneck: although many newly discovered phages show robust activity in controlled laboratory settings, few are likely to reach clinical application (Strathdee et al., 2023; Turner et al., 2024). One contributor to this disconnect is the reliance on *in vitro* assays that probe phage activity only against bacteria in early exponential growth. In these assays, bacteria are typically studied as planktonic cultures in liquid media or as planktonic like cells embedded in low percentage agar, conditions that fail to recapitulate the spatial structure and protective extracellular matrix of most infections, or established colonisation of pathogens *in situ*. Indeed, with the notable exception of bloodstream infections, the majority of clinically important infections such as chronic wound infections, device-associated infections, respiratory infections, gastrointestinal (GI) infections and urinary tract infections (UTIs), as well as osteomyelitis, frequently manifest as sessile communities with altered susceptibility to both antibiotics and phages (Vuotto et al., 2014; Kolpen et al., 2022; Perry and Tan, 2023).

For phage testing, planktonic susceptibility assays are often complemented by “biofilm assays” in which bacteria are grown on abiotic surfaces, such as the walls of plastic polymer microtiter plates, or beads (Meneses et al., 2023). These systems provide useful models of surface-associated growth and may capture selected features of biofilms on medical materials, including endotracheal tubes, drainage tubes and urinary catheters. However, attachment to an abiotic surface represents only one form of biofilm-associated growth: bacterial communities in infections may also occur as aggregates without attachment to a solid surface. Assays that use surface attachment and retained biomass as endpoints therefore do not necessarily capture all clinically relevant forms of organised bacterial growth. This raises a more fundamental question: which bacterial growth states should be included under the term “biofilm”?

The term “biofilm" encompasses diverse forms of organised microbial growth rather than a single, uniform phenotype. Classical definitions emphasise surface attachment and a self-produced extracellular matrix, whereas broader definitions also include non-attached aggregates and communities embedded in partly host-derived material (Donlan and Costerton, 2002; Flemming et al., 2016; Sauer et al., 2022; Kragh et al., 2023). The IUPAC definition accommodates this diversity by including microbial aggregates whose cells adhere to each other and/or to a surface. Attachment to plastic is therefore not a defining requirement of biofilm growth (Gold and McNaught, 2025). Moreover, the amount of biomass retained on an abiotic surface does not necessarily capture bacterial properties relevant at the site of infection, such as mucoidy or capsule thickness (Hu et al., 2020; He et al., 2023). This distinction motivated us to develop a complementary assay to assess phage activity against established, slime-producing bacterial populations.

Among the most concerning multidrug-resistant pathogens is *Klebsiella pneumoniae*, a Gram-negative bacterium responsible for a wide spectrum of severe healthcare-associated infections, including pneumonia, UTIs, meningitis and bacteremia. Its clinical relevance is emphasized by its formidable array of virulence factors and an extraordinary capacity to acquire AMR determinants. The WHO designates *K. pneumoniae* as a “critical priority” pathogen owing to its capacity to produce carbapenemases and other β-lactamases that severely limit therapeutic options (World Health Organization, 2017). The convergence of AMR with the hypermucoviscous (HMV) phenotype further exacerbates disease severity by impairing host cell phagocytosis (Walker et al., 2019). HMV strains are identified by a positive string test, reflecting high colony viscosity. Its frequent convergence with excessive production of capsular polysaccharide (CPS) often manifests in a characteristic mucoid colony morphology. CPS constitutes a major component of the EPS matrix, a structural scaffold central to the formation of biofilms, facilitating surface adhesion while protecting cells from host immune defenses and antibiotic penetration (Vuotto et al., 2014; Stewart, 2015; Chung, 2016; Paczosa and Mecsas, 2016; Rathore et al., 2022). The establishment of resilient, slimy biofilms on medical devices and host tissues is a major impediment to successful treatment, frequently leading to chronic, persistent and recurrent infections (Vuotto et al., 2014).

To bridge the persistent gap between laboratory efficacy and clinical applicability, a systematic evaluation of laboratory-isolated phages is essential. Here, we describe an easy-to-implement, standardized assessment of our *K. pneumoniae* phage library, comprising 81 isolates, designed to better reflect infection-relevant growth conditions. In this framework, phages are progressively tested against both actively proliferating and stationary, surface-grown bacteria. This approach provides insight into laboratory-isolated phages’ frequent inability to eradicate an established biofilm growth, thereby highlighting the limited translatability of conventional planktonic, early-growth phase *in vitro* findings. Our workflow is conceptually aligned with recent proposals for “clinical phage microbiology”, which emphasize the importance of incorporating biofilm associated models as an intermediate step between traditional planktonic assays and *in vivo* testing (Rimon et al., 2025). Recognition of this discrepancy motivated the development of a methodology aimed at prioritizing phage candidates’ activity against clinically derived *K. pneumoniae* isolates. Consequently, our strategy reduces the number of candidates requiring further testing, enabling more detailed evaluation of the selected phages.

## Methods

### Culture Conditions and Strains

All 81 phage samples present in our phage bank were isolated from sewage water samples collected across various sewage treatment plants across Germany against clinical *K. pneumoniae* strains, as previously described (Selpiev et al., 2025). All phage samples were propagated and stored in LB medium (Sambrook and Russell, 2001). All 18 *K. pneumoniae* strains were provided by either hospitals or veterinary clinics from Germany. HMV phenotype was determined via string test by examining whether a colony produced >5 mm long filament when stretched with an inoculation loop (Shon et al., 2013). Host strains were cultured from single colonies in LB medium at 37 °C. Slime production was tested by incubating bacterial culture for 16 h and spreading it on an LB agar plate with a soaked cotton swab; the swabbed plate was incubated for an additional 16 h at 37 °C.

### Antibiotic Activity Testing

*K. pneumoniae* strain ID11 (Table 1) was cultured in LB for 16 h. A cotton swab was soaked in bacterial culture and spread on 1.5% LB agar plates. Antibiotic discs containing imipenem (10 µg), meropenem (10 µg), ciprofloxacin (5 µg), piperacillin/tazobactam (30/6 µg), and cefazolin (30 µg) were dispensed onto ‘swabbed’ plates under two conditions. Under the first condition, the freshly swabbed lawn was incubated together with antibiotics for 24 h at 37 °C. Under the second, the antibiotic discs were dispensed onto a plate with a mature bacterial slime and incubated for 24 h at 37 °C to produce comparative diffusion result. The qualitative demonstration was performed to only assess the presence of an inhibition zone.

**Table 1:** Background information of the 18 tested *Klebsiella pneumoniae* strains including respective sequence type, K-type, colony morphology, extracellular polymeric substance (EPS) production level, hypermucoviscosity (HMV) phenotype, and Congo Red Agar (CRA) biofilm assay result.

| **Strain ID** | **Sequence Type** | **K-type** | **Colony morphology** | **EPS production** | **HMV phenotype** | **CRA biofilm** |
|---|---|---|---|---|---|---|
| 1 | ST11 | K64 | glossy | high | + | + |
| 2 | ST11 | K64 | matte | low | - | + |
| 3 | ST11 | K64 | matte | low | - | + |
| 4 | ST792 | K25 | glossy | low | - | + |
| 5 | ST792 | K25 | glossy | moderate | - | - |
| 6 | ST15 | K24 | glossy | low | - | + |
| 7 | ST45 | K62 | glossy | moderate | - | + |
| 8 | ST1537 | K64 | glossy | high | + | + |
| 9 | ST23 | K1 | glossy | high | + | + |
| 10 | ST6818 | K60 | glossy | low | + | + |
| 11 | ST23 | K1 | glossy | high | + | + |
| 12 | ST3870* | K57 | glossy | moderate | - | + |
| 13 | ST4741 | K63 | glossy | high | - | + |
| 14 | ST2159 | K1 | glossy | high | - | + |
| 15 | ST967 | K19 | glossy | high | - | + |
| 16 | ST65 | K2 | glossy | moderate | + | + |
| 17 | ST4936 | K2 | glossy | high | + | + |
| 18 | ST5618* | K31 | glossy | high | - | + |

(\*) indicates a disagreement of 1 locus within a 7 multi-locus sequence typing

### Congo Red Agar (CRA) Biofilm Assay

The CRA biofilm assay was performed according to (Freeman et al., 1989), with minor modifications. Bacterial strains were streaked and swabbed on 1.5% agar plates made from BHI supplemented with 5% (w/v) sucrose and 0.1% (w/v) Congo Red. After 18 h long incubation at 37 °C, the colony and lawn pigmentations were assessed. Black coloration was considered positive, while pink was considered negative. The CRA results for colonies and lawns were compared.

### Phage Activity – Double-Agar Overlay (DAO) Spot Assay

The technique was performed according to Kropinski et al. (2009) with the following modifications (Kropinski et al., 2009). Original phage isolation host strains were grown as liquid cultures until OD_600_ = 0.6. The culture was mixed with liquid 0.7% LB agar at 10% (v/v) and overlayed on 1.5% LB agar plates. Once solidified, 5 µL of undiluted phage samples were spotted onto the surface and incubated at 37 °C for 16 h. Plates were observed for presence of clearance zones. The experiment was performed twice independently.

### Phage Activity – Developing Lawn

Original phage isolation host strains were cultured in LB for 16 h. A cotton swab was soaked in bacterial culture and spread on 1.5% LB agar plates. Once dried, 5 µL of undiluted phage samples were spotted onto the surface and incubated at 37 °C for 16 h. Plates were observed for presence of clearance zones. The experiment was performed in duplicates.

### Phage Activity – Mature Lawn

Original phage isolation host strains were cultured in LB for 16 h. A cotton swab was soaked in bacterial culture and spread on 1.5% LB agar plates, incubating the plates at 37 °C for an additional 24 h. Once absorbed, the plates were incubated at 37 °C for 16 h. 5 µL of undiluted phage samples were spotted onto mature lawn and incubated at 37 °C for additional 24 h. Plates were observed for presence of clearance zones. The experiment was performed in duplicates.

### Microtiter Plate Biofilm Degradation Assay

Biofilms were formed by inoculating *K. pneumoniae* cultures grown for 18 h at 37 °C at 10% (v/v) in a 96-well tissue-culture treated microtiter plate. Wells were filled to 200 µL in every step and washed twice with PBS after every step. Microtiter plates were incubated for 48 h at 37 °C to allow for biofilm formation. Post-biofilm formation, the well contents were replaced with phage samples at ∼1×10^8^ PFU/mL and incubated at 37 °C for an additional 24 h. Crystal violet (CV) and resazurin readouts were done according to (Peeters et al., 2008) with some modifications. The wells were incubated in 0.005% (w/v) resazurin solution for 30 min at 37 °C, followed by a fluorescence-based readout (Ex/Em 544/590 nm). Afterwards, the biofilms were fixed with 70% ethanol over 5 min. Biomass was stained in 0.1% (w/v) CV solution for 20 min. The dye was solubilised in 70% ethanol with an absorbance read out at 590 nm. The plate reader used was BMG Labtech FLUOstar Omega. The positive control strain was *K. pneumoniae* of sequence type ST307 with a K-locus of KL102 and an O-type of O2afg. The negative control strain was *E. coli* O1:H7 of sequence type ST95, phylogroup B2, and a K1 capsular type. The experiment was performed twice independently.

### Plaque Assay - Phage Titer-Dependence

10 randomly selected phages, active against mature mucoid growth, were 10-fold serially diluted in LB. The dilutions were spotted on DAO and the mature lawn plate (generated as described earlier) with 2 µL per dilution. The DAO-spotted plate was incubated at 37 °C for 16 h, ensuring comparable undiluted starting titers of 10^10^ PFU/mL across samples. Phage activity on mature lawn was recorded immediately post-spotting and after a 24 h incubation at 37 °C. The lowest titer producing spot clearing was recorded.

### Phage Amplification Assay – Mature Lawn

A representative panel of 7 phages was selected to test amplification on a mature bacterial lawn. The samples were spotted twice on mature lawn plates (generated as described earlier), with 5 µL per spot at a titer of 10^10^ PFU/mL. Once dried, one of the spots was ‘excised’ with a 1 mL pipette tip and deposited into 1 mL of SM-buffer. The buffer was incubated at 37 °C 600 RPM thermomixer for 1 h. Phage suspension was treated with 7% (v/v) chloroform and centrifuged at 16,000 × g for 1 min, transferring the supernatant. The plates were incubated at 37 °C for 24 h, and the other spot was ‘excised’ and processed in a similar manner. Both samples were later quantified by spotting 10-fold serial dilutions on DAO, and enumerated by counting plaques and adjusting them to the corresponding dilution according to (Kropinski et al., 2009).

## Results

### Modeling *Klebsiella* Infection Stages Using Agar-Based Phage Assays

Developing therapeutically relevant bacteriophages requires screening platforms that capture key physiological features of infection while maintaining experimental reproducibility and throughput. Although many phages exhibit robust activity in standard laboratory assays, only a small fraction remains relevant for clinical applications. A major limitation of conventional assays is that they are performed under conditions where bacterial EPS is minimal or absent and therefore do not reflect surface-associated growth. To illustrate this limitation in a simple surface-associated system, 18 distinct *K. pneumoniae* strains were streaked on LB agar and evaluated for EPS secretion based on a purely visual lawn morphology and turbidity (Table 1). Strains were classified as high, moderate or low EPS producers based on lawn morphology: glossy, slimy lawns with visibly increased thickness were categorized as high EPS producers, whereas matte lawns with minimal visible growth were categorized as low EPS producers (Figure 1A).

**Figure 1:**
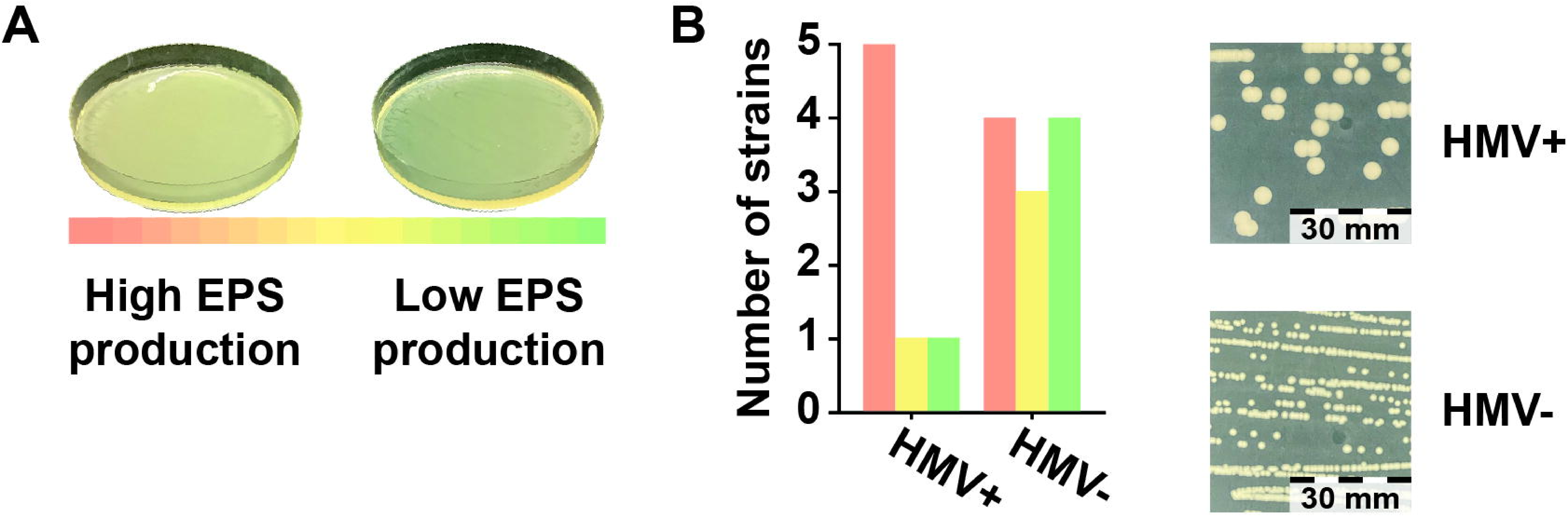
Phenotypic characterization of the 18 tested *K. pneumoniae* strains. (A) Strains demonstrating high (orange) and low (green) extracellular polymeric substance (EPS) production on swabbed lawn LB plates. (B) Colonies of hypermucoviscous (HMV) and non-HMV strains (right) along with the distribution of the 18 tested strains based on both their exhibited HMV phenotype and EPS production (left).

The HMV phenotype was assessed using the string test to examine its association with EPS production. High EPS production was frequently observed among HMV-positive *K. pneumoniae* strains with 5 of the 7 strains exhibiting this phenotype (Figure 1B, left). In contrast, HMV-negative strains showed no clear correlation with EPS levels, displaying a more even distribution across the 11 strains. Notably, HMV-positive strains typically formed larger, glossy colonies, suggesting potentially increased CPS production (Figure 1B, right). While HMV positivity was often associated with high EPS production, high EPS-producing strains were also observed among HMV-negative isolates.

The slimy layer formed by high EPS-producing strains can act as a barrier to antimicrobial efficacy under surface-associated growth conditions. To illustrate this, qualitative antibiotic susceptibility was assessed by comparative disc diffusion on an HMV-positive, high EPS-producing strain, using freshly swabbed and pre-incubated lawns (Figure 2A). While all antibiotics tested produced visible zones of inhibition on a freshly swabbed lawn, no zones of inhibition were observed on pre-incubated lawns with established slime. This absence of inhibition zones on pre-incubated lawns suggests that matrix rich, surface associated growth may limit antibiotic efficacy. This possibly reflects both restricted antibiotic penetration and the presence of densely packed, nutrient limited cells with reduced division rates. Because the two conditions also differ in growth phase at the time of exposure, this comparison is illustrative rather than a quantitative measure of matrix-associated tolerance.

**Figure 2:**
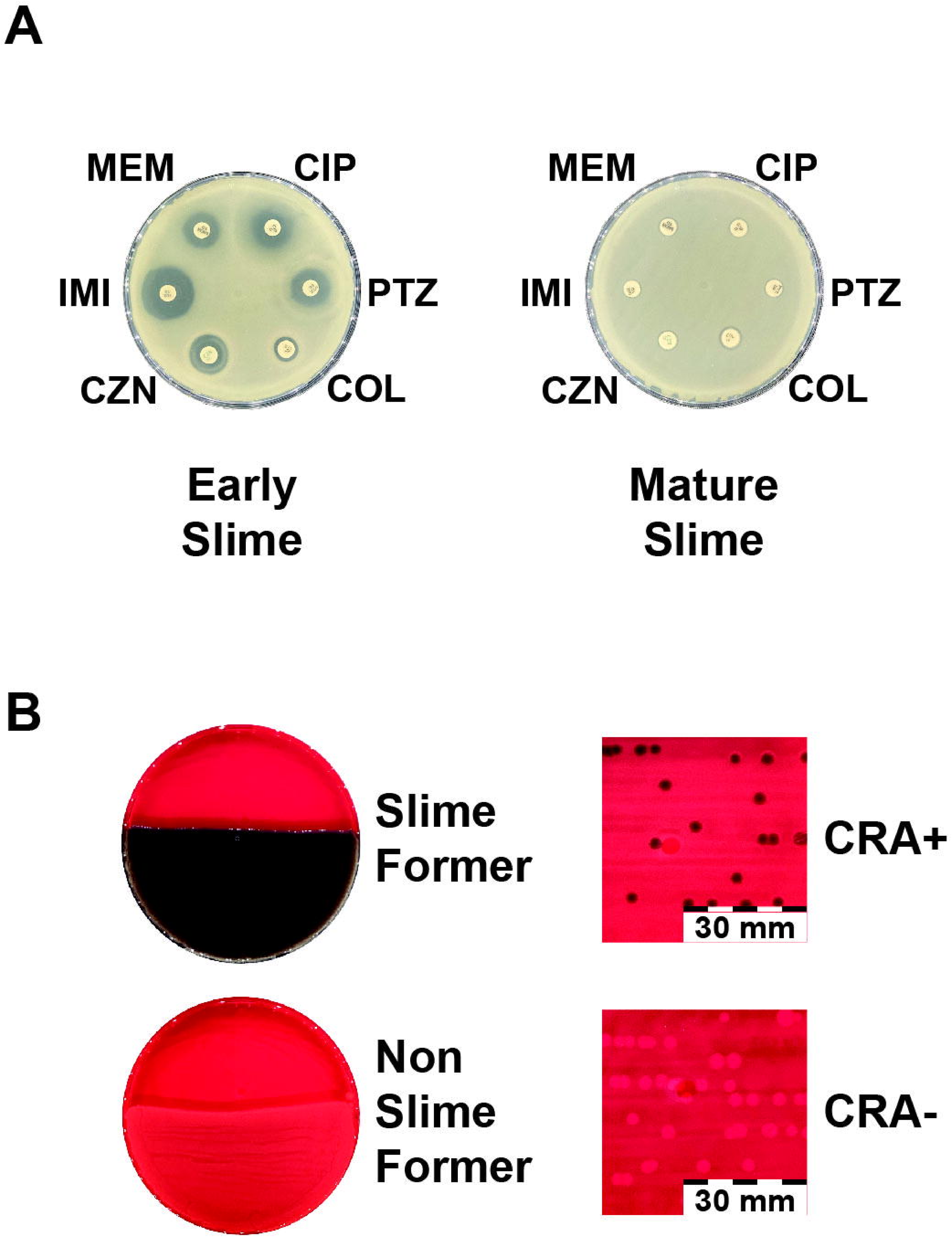
Antibiotic susceptibility and biofilm associated phenotypes during adherent growth. (A) Efficacy of ciprofloxacin (CIP), piperacillin (PTZ), cefazolin (CZN), imipenem (IMI) and meropenem (MEM) as antibiotic discs on a high EPS-producing strain at the early and late stages of adherent growth. (B) Slime forming strains (black) and non-slime forming strains (red) were tested on Congo Red Agar as single colonies (right) and bacterial lawns (left).

To validate whether slime production correlated with biofilm-related phenotypes, all strains were qualitatively evaluated using the Congo Red Agar (CRA) assay (Freeman et al., 1989). Of the 18 *K. pneumoniae* strains tested, 17 exhibited a positive CRA phenotype, characterised by blackened colonies and lawns (Figure 2B), suggesting slime-forming capacity even among low EPS-producing isolates (Cho et al., 2022). These findings reinforce the notion that biofilm-associated phenotypes are widespread among clinical *K. pneumoniae* isolates.

Biofilm formation not only limits antibiotic efficacy but can also render phages, that are otherwise effective against planktonic cells, ineffective. To address this, we developed an easy-to-use, three-stage agar-based model that could be viewed to approximate progressive *K. pneumoniae* infections such as those occurring in the GI, respiratory, or urogenital tracts (Figure 3). This framework provides a rationally simplified yet physiologically informed platform for evaluating phage performance across bacterial growth states encountered in diseases such as pneumonia, dysentery or cystitis.

**Figure 3:**
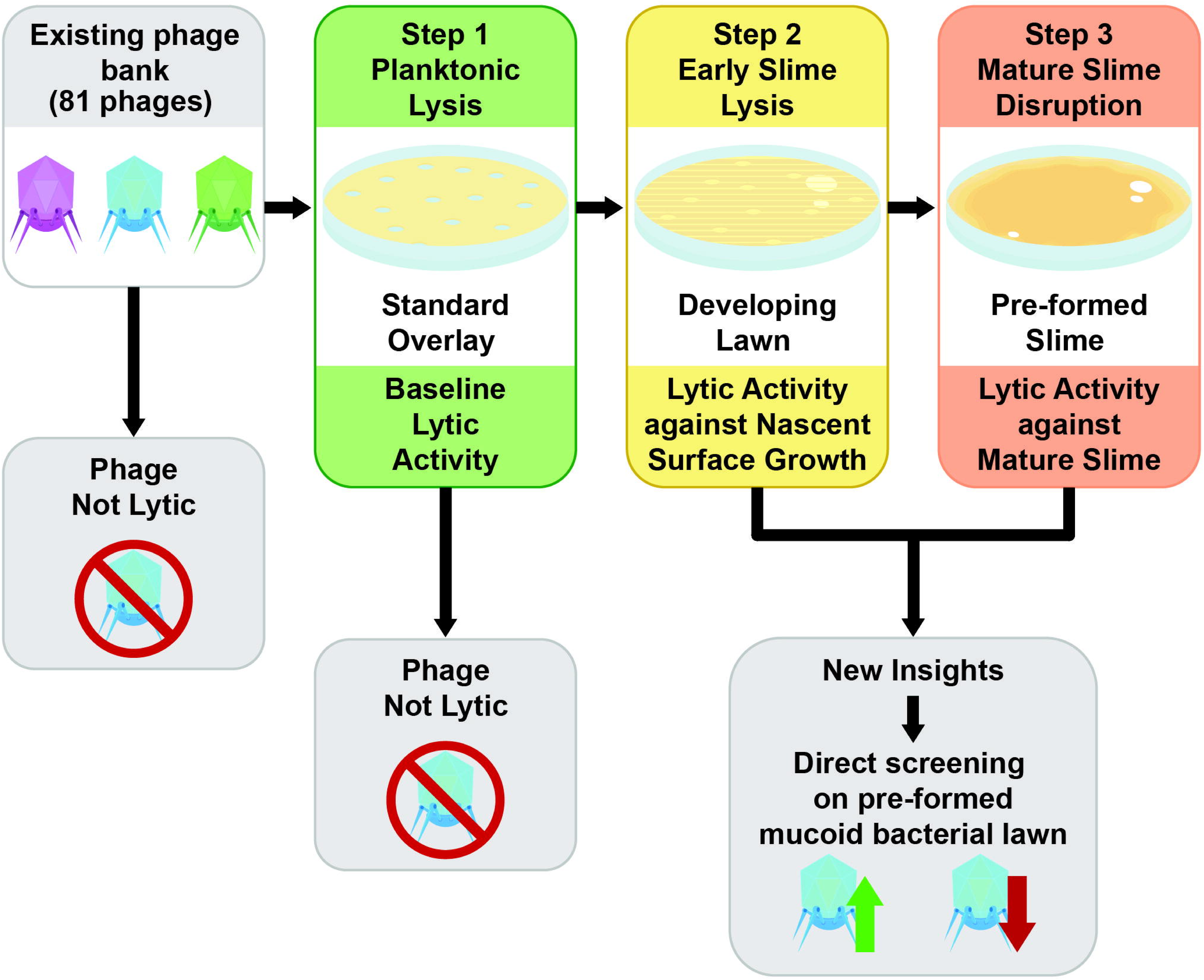
*In vitro* pipeline for screening therapeutic phage efficacy on different bacterial growth states cultured on LB agar plates. The pipeline makes use of an existing phage bank and focuses on progressively testing lytic phages only. Step 1 validates activity in a double-agar overlay and corresponds to planktonic cell lysis; phages not exhibiting lysis are eliminated from further testing. Step 2 assesses activity on a nascent adherent growth. Phages exhibiting lysis in step 2 are spotted, in step 3, on a pre-formed lawn which corresponds to a mature slime. Results from steps 2 and 3 are used to evaluate phage efficacy to degrade dense growth conditions of pathogens.

### Stage 1: Early Dispersed Colonization

The first stage employs a double-agar overlay (DAO) spot assay to represent early infection conditions where *K. pneumoniae* cells are dispersed within a hydrogel-like environment (Figure 4A, DAO). This semi-solid matrix can be viewed to approximate key physical properties of certain tissues such as epithelial mucus layers, including increased viscosity and with restricted diffusion of phages and nutrients during initial tissue colonization (Figure 4B, Planktonic cells). Although agar-based matrices cannot fully reproduce the complex host mucus milieu, which comprises immunoglobulins, antimicrobial peptides, DNA nets and immune cell activity, this stage captures essential physical features such as restricted diffusion, altered metabolite gradients, and limited phage mobility characteristic of early mucosal infections.

**Figure 4:**
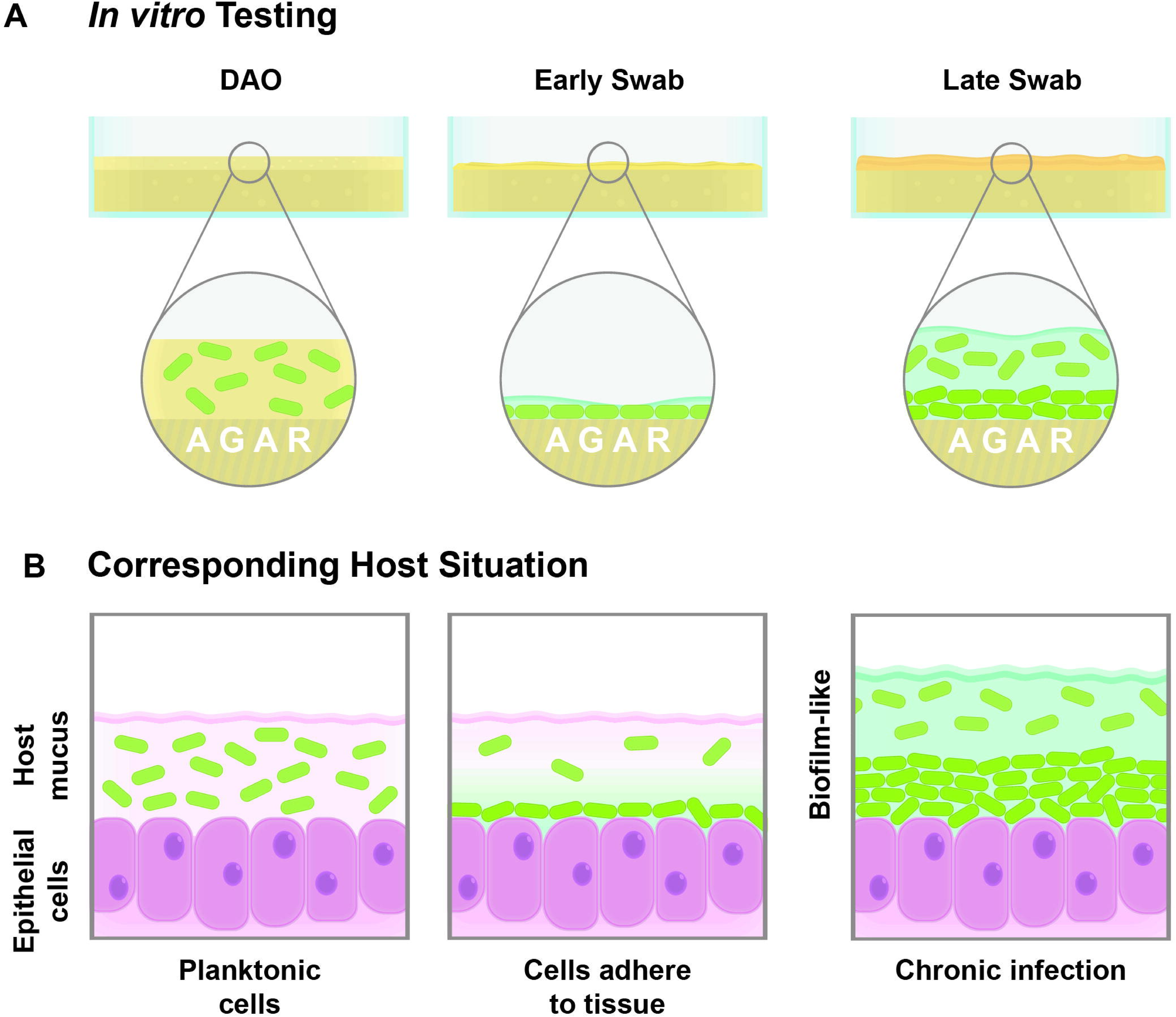
Schematic representation of bacterial growth states corresponding to each *in vitro* testing step. (A) Double-agar overlay (DAO) embeds bacteria in a semi-solid colloidal matrix that allows limited diffusion and mobility representing planktonic growth. Swabbing bacteria on agar surface allows for adherent growth with secretion of extracellular polysaccharide in the early stages; further incubation produces late-stage lawns composed of layered bacteria in a self-embedded matrix. (B) Each step represents a reductionist model of different bacteria-host colonization stages. DAO imitates early colonization of an epithelial mucus with its increased viscosity and restricted bacterial motility. Early swabbed lawns mimic bacterial attachment to host epithelium while late swabbed lawns imitate stable bacterial populations persisting in a protective matrix during the late colonization stages.

### Stage 2: Surface Adherence and Initial EPS Expression

The second stage models early surface colonization by spreading concentrated bacterial suspensions onto agar surfaces using swabs (Figure 4A, Early Swab). This stage serves as a simplified representation of early *Klebsiella* colonization of mucosal epithelia or medical-device surfaces, such as ventilation tubing or catheters. It assesses phage activity during the establishment of surface-associated growth, early EPS expression, and the onset of slime production, before the development of the dense, mucoid lawn (Figure 4B, Cells adhere to tissue). While the model does not include host surface receptors, immune effectors, or hydrodynamic forces, it provides a practical system for evaluating phage activity against rapidly growing, surface-attached bacteria in early infection stages.

### Stage 3: Mature Mucoid Matrix Formation

The third stage models mature, multilayered growth by allowing extended incubation for thick, mucoid bacterial lawns to develop prior to phage exposure (Figure 4A, Late Swab). This step may approximate selected features of persistent chronic or subacute biofilm-associated infections, including dense EPS matrices, spatial heterogeneity, hypoxic microenvironments, and increased antimicrobial tolerance, as observed in established *K. pneumoniae* communities *in vivo* (Figure 4B, Chronic infection). Extended incubation and high cell density are likely to result in a shift towards stationary-phase-like physiology, with reduced cell division and metabolic activity of the bacteria. While alginate or agar-based systems cannot fully replicate host microenvironments such as oxygen gradients, immune interactions, or mucin binding, this stage provides a useful phenotypic surrogate for established, matrix-rich bacterial growth.

### Translational Value of the Model

Despite the inherent simplicity of these *in vitro* assays relative to the complexity of human mucosal tissues, this three-stage framework provides a valuable, mechanistically informed approach to phage evaluation. It enables systematic assessment of phage candidates across physiologically relevant bacterial states, from planktonic cells through early surface colonization to mature, matrix-rich growth, thereby stratifying them into three distinct categories (Supplementary Table 1). The first stage identifies phages capable of lysing actively proliferating planktonic cells, evidenced by lysis zones in the double-agar overlay (Figure 5A). The second stage identifies phages that can additionally replicate in newly surface-associated, actively proliferating bacteria prior to the formation of a protective mucoid layer, demonstrated by lysis on freshly swabbed lawns (Figure 5B). Finally, phages retaining activity in the third stage are identified by their ability to degrade the dense matrix that appears in pre-formed lawns. Clearing of these thick, raised mucoid lawns could reflect bacterial lysis, degradation of extracellular material, or a combination of both (Figure 5C).

**Figure 5:**
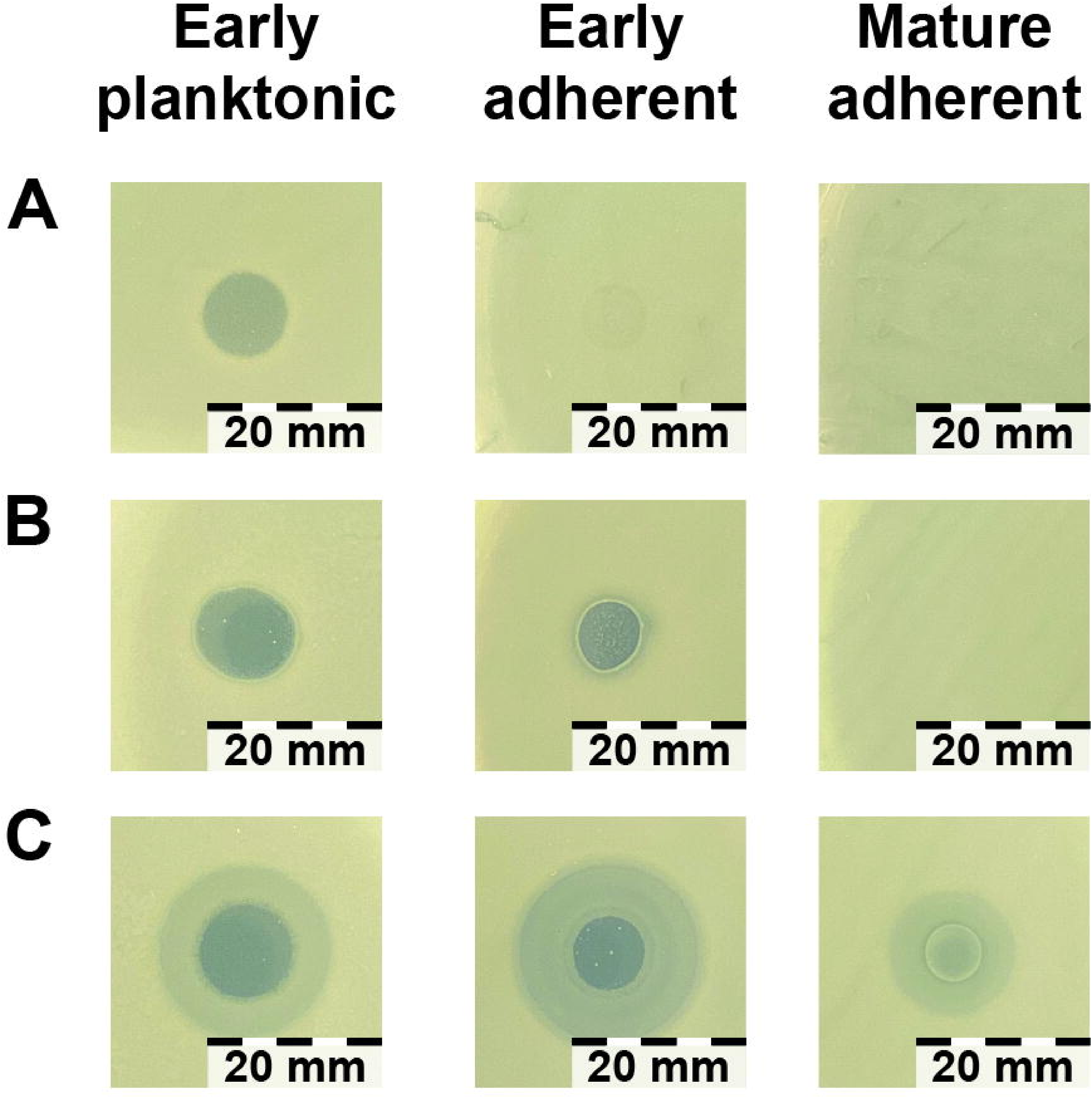
Representative results of bacterial lawns generated via double-agar overlay (early planktonic) and swabbing (early- and mature adherent) spotted with different phages. (A) Phage capable of lysing only early planktonic cells. (B) Phage capable of lysing both early planktonic and early adherent cells. (C) Phage capable of lysing cells in early planktonic, early adherent and mature adherent states.

### Majority of Phage Isolates Do Not Retain Activity across Growth States

From our phage collection, 81 *K. pneumoniae* phages were evaluated using the screening pipeline described above to determine the fraction of laboratory isolated phages that retain activity under infection-relevant conditions. All 81 phages, originally isolated using planktonic bacterial cultures, exhibited clear lytic activity in the double-agar overlay, thereby successfully passing the first screening step, which confirms susceptibility of actively growing planktonic cells (Figure 6A). Because DAO conditions do not permit bacterial self-matrix formation, this assay does not assess a phage’s ability to penetrate or degrade bacterial EPS. Instead, phages diffuse freely through the semi-solid matrix and lyse embedded bacterial cells while leaving the agar structure intact (Figure 6B, Early planktonic).

**Figure 6:**
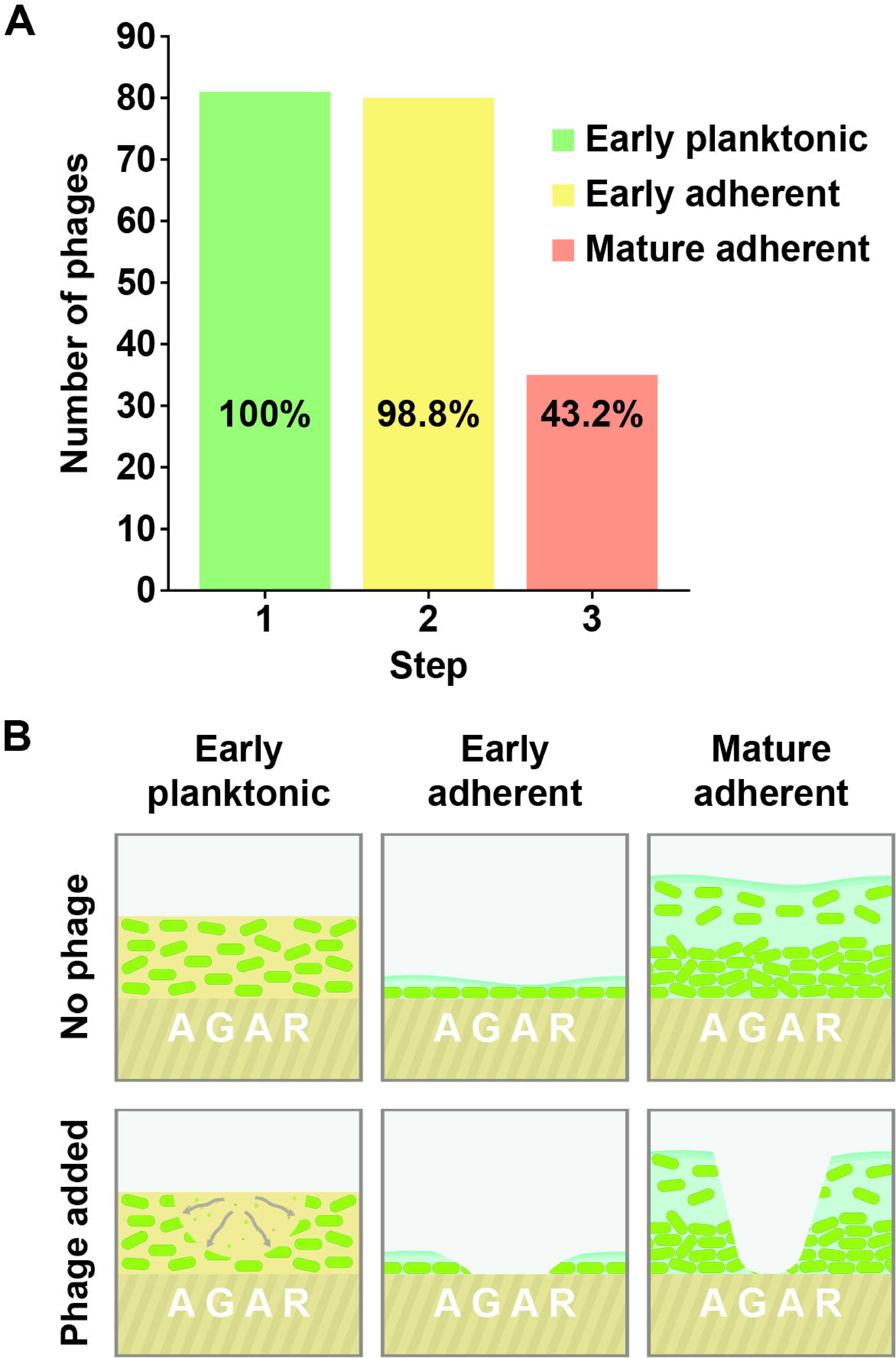
Proportion of our *K. pneumoniae* phage library, inducing bacterial lysis across different *in vitro* growth states. (A) Distribution of 81 phage candidates, exhibiting lysis across early planktonic, early adherent and mature adherent states corresponding to the three pipeline steps. (B) Schematic representation of phage-induced mucoid matrix degradation in the three *in vitro* growth states. Phage diffuses through agar overlay, lysing the pre-embedded early planktonic cells leaving the gelatinous polysaccharide matrix intact. In early adherent state, phage lyses a layer of surface-associated cells and degrades secreted extracellular polysaccharides. In a mature adherent state, phage disrupts the established matrix.

When tested against freshly swabbed, surface-grown bacterial lawns, representing early surface colonization, 80 of 81 (99%) phages retained detectable lytic activity. Only a single isolate failed to lyse adherent bacteria prior to visible matrix accumulation. Under these conditions, lysis remained spatially confined to the site of application rather than diffusing through a semi-solid medium (Figure 6B, Early adherent). As these first two stages represent similar bacterial growth states, differing primarily in surface attachment, phage efficacy was largely preserved.

In contrast, a marked reduction in phage activity was observed when tested against mature, mucoid bacterial lawns. Of the 80 phages that progressed to the third step, only 35 (43%) retained observable activity, indicating that more than half of the isolates were ineffective against this established mucoid matrix (Figure 6A). Notably, 66 of 81 (81%) phages exhibited a “halo” on DAO, a less transparent zone surrounding the plaque, which did not correlate with stage 3 efficacy. However, 32 (91%) out of the 35 phages that retained activity in stage 3 displayed halo formation, suggesting that while halo presence alone is not predictive of phage efficacy, its absence may be associated with reduced performance under these conditions. As in earlier stages, phage activity remained spatially confined to the site of application; however, activity at this stage likely reflects the ability of phages to degrade the matrix-rich surface associated material (Figure 6B, Mature adherent).

### Activity of phages is based on matrix degradation, not on replication

To understand what biological phenomena drive the formation of clearance zones, we decided to see whether stage 3 performance was governed by a local phage concentration itself, or whether slime degradation was independent of phage titer as replication events would quickly increase local phage numbers. To this end, a randomly selected panel of 10 phage-host combinations exhibiting positive stage 3 performance was tested. Interestingly, a degree of titer dependence was pair-dependent with halo-producing phages seemingly staying active at lower dilutions (Figure 7A). Notably, some phages exhibited slime clearing already within 20 min after spotting at room temperature. This rapid onset was earlier than expected for completion of a productive infection cycle under the conditions tested, suggesting that initial clearing may reflect depolymerase-mediated enzymatic activity rather than depend on phage replication alone.

**Figure 7:**
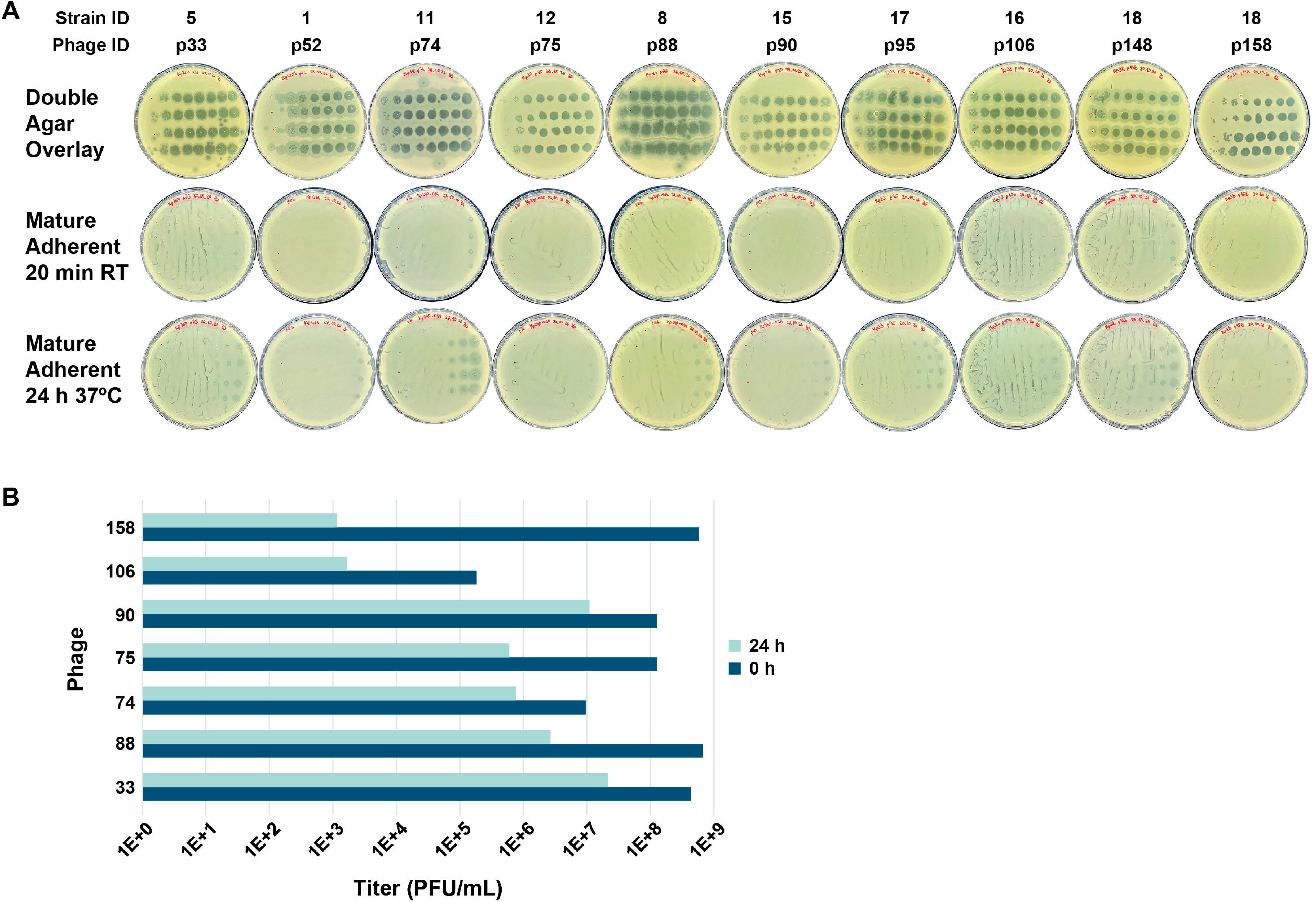
(A) Titer-dependence of ten randomly selected stage 3 positive phages tested across two different bacterial growth states. The 10-fold serially diluted phages were tested against their respective isolation strains on double-agar overlay and mature adherent lawn. Phage activity on mature lawn was recorded directly after spotting and after 24 hour incubation at 37 °C. Serial dilutions were spotted four times per plate. The results serve demonstrative purposes without an intent to provide a quantitative or statistically significant readout. (B) Presence of phage replication on a mature bacterial lawn. An array of representative phages was selected and tested for incubation on a mature mucoid slime; the phage sample titer was standardised before application, and measured immediately post-spotting and post-24 h incubation at 37 °C. The data represents an average of 3 technical replicates for each phage-bacteria pair.

To elucidate whether phage-mediated matrix degradation of the mucoid layer was caused by phage replication, phages with identical titers were spotted on mature lawns. In order to enumerate the number of phages from the spots, defined cut-outs of agar were extracted immediately after spot drying, and 24 h post incubation at 37 °C, respectively. In all cases, quantified infectious titres recovered (after chloroform treatment) post incubation were lower, thus indicating that net phage amplification does not occur. Every single pair exhibited the same result, a stark several log_10_-fold titer decrease post-incubation, therefore making enzymatic activity as the primary driver of mucoid matrix degradation more likely (Figure 7B).

### Phage Activity against Pre-formed Biofilms in Plastic-surface Microtiter Assays

To further evaluate whether the outcomes of the agar-based screening translated to a liquid-based format, we quantified biofilm biomass and metabolic activity employing the widely used but physiologically limited static microtiter plastic-polymer plate model, with its simplified growth conditions and highly variable crystal violet (CV) and resazurin readouts. Bacterial strains were allowed to establish plastic-attached biofilms for 48 h prior to phage addition, modelling treatment of an established sessile community rather than prevention of initial attachment. A total of 10 randomly selected phages, comprising five with activity in Stage 3 and five without, and different isolation hosts, were tested (Table 2). Phages were incubated for 24 h prior to quantification of residual biomass by CV staining and metabolic activity via resazurin conversion. The positive assay control corresponded to clinical *K. pneumoniae* of ST307 sequence type and of O2afg serotype. The negative assay control corresponded to *E. coli* O1:H7. Both strains produced consistently stable readouts in a CV assay.

**Table 2:**
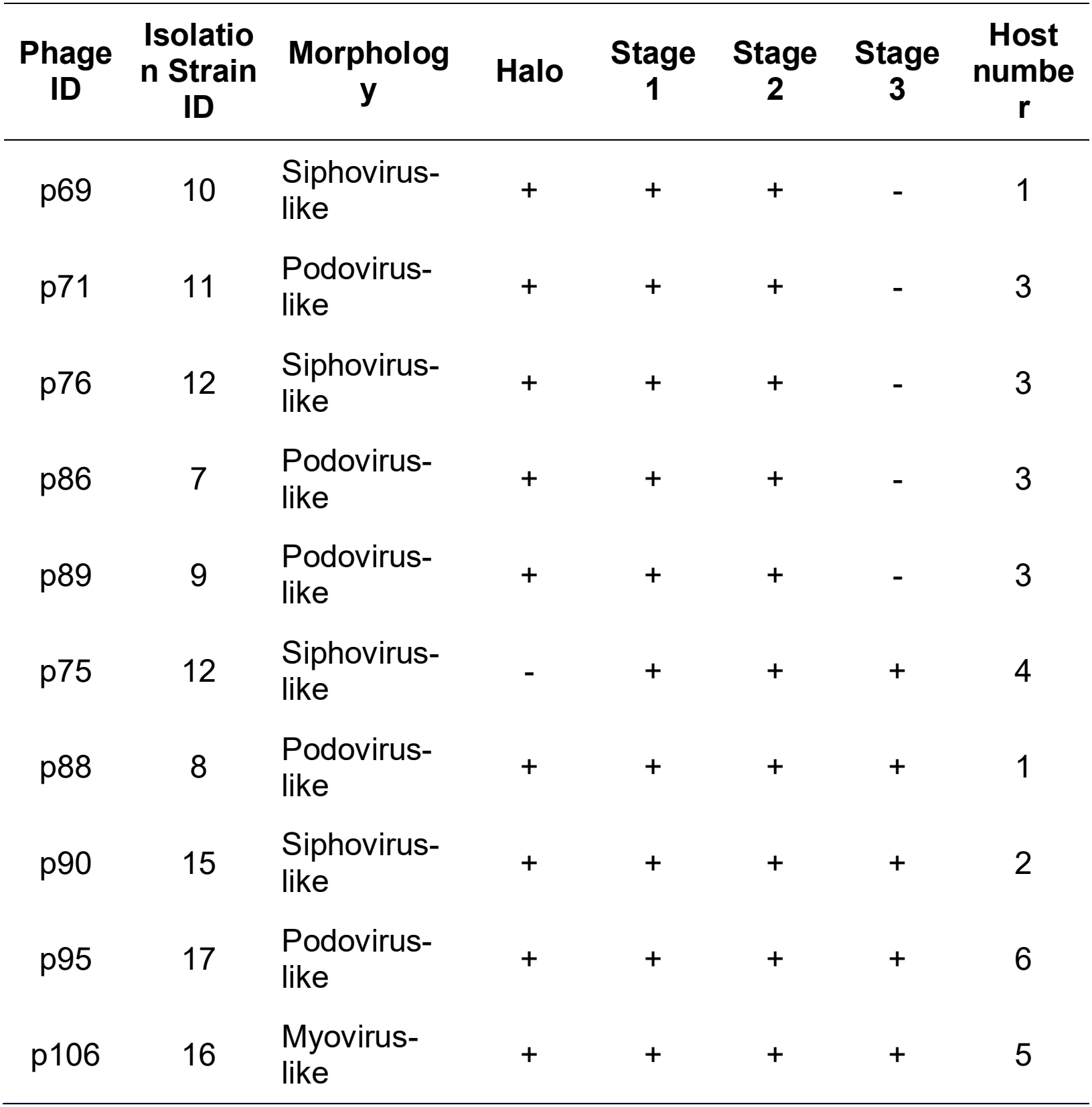
Information on 10 representative phages outlining their isolation host, as well as physical parameters such as morphotype, presence of a halo, number of susceptible hosts and pipeline performance. The phages were randomly selected to have five stage 3-positive and five stage 3-negative phages, while ensuring that each phage within a group has a unique isolation host.

Across all tested combinations, both assays indicated substantial plastic-attached biofilm retention following phage treatment, with only modest and variable changes relative to untreated controls (Figure 8). CV measurements for both phage groups generally remained within the same order of magnitude as their respective controls, with broad overlap across conditions and no clear separation between groups. (Figure 8A, C). In line with previous reports on static microtiter, plastic-attached biofilm assays, replicate values showed considerable variability, reflecting sensitivity to local differences in attachment, matrix retention, and operator-dependent handling.

**Figure 8:**
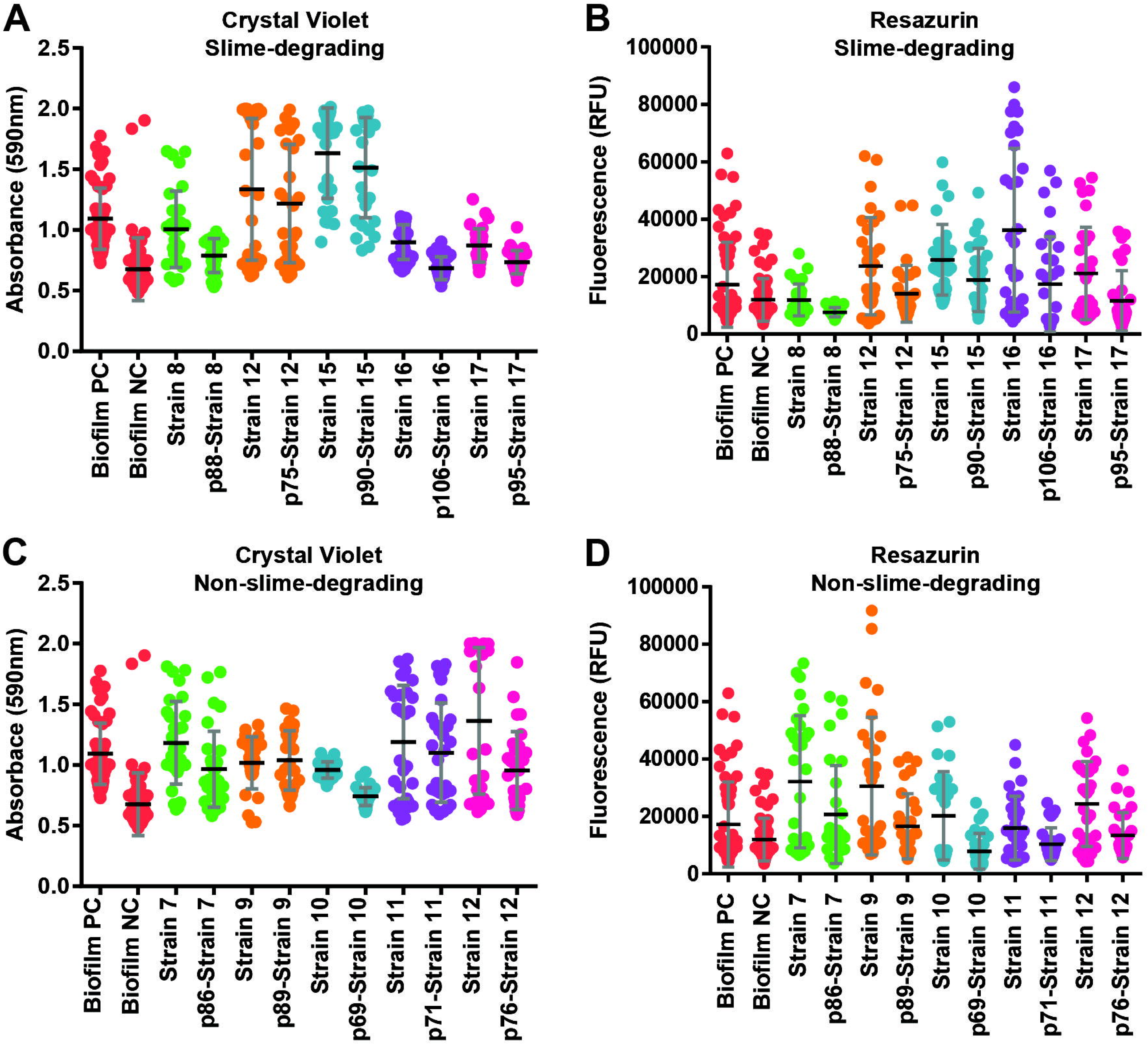
Effect of phage treatment on pre-formed *K. pneumoniae* biofilms in a microtiter plate biofilm assay. Pre-formed 48 h *K. pneumoniae* biofilms treated with phages at 10^8^ PFU/mL for 24 h. Biofilm biomass was quantified through crystal violet (CV) staining (590 nm) and metabolic activity through resazurin reduction (Ex/Em 544/590 nm). (A) Residual biomass was quantified after treatment with 5 representative slime-degrading phages (Table 2); (B) bacterial metabolic activity after treatment with the same 5 phages. (C) CV quantification of residual biomass after treatment with 5 representative non-slime-degrading phages (Table 2); (D) bacterial metabolic activity after treatment with the same 5 phages. Phage-untreated biofilms served as controls; positive control strain was *K. pneumoniae* ST307 while negative control was *E. coli* ST95. The sample sets represent 15 technical replicates over 2 independent experiments (n=30). Error bars represent SD. The results are presented descriptively as an exploratory assessment of biofilm biomass and metabolic activity following phage treatment. Error bars indicate standard deviations. No inferential statistical comparisons were performed.

The resazurin readout, reflecting biofilm-associated metabolic activity, exhibited an even wider distribution, with no consistent decrease across all phage-host combinations. Some phages that retained activity in the agar-plate-based assay showed reductions in resazurin signal for selected strains (Figure 8B), whereas others had little measurable effect; similarly, phages lacking stage 3 activity did not display a consistent pattern relative to controls (Figure 8D).

Taken together, these results indicate that while phage treatment can modulate biomass and metabolic activity in pre-formed, plastic-attached biofilms, the observed effects are heterogeneous and not readily distinguished by measurements that reflect total biomass and metabolic activity across the entire well. These observations suggest that agar-based and microtiter assays capture different aspects of phage-biofilm or phage-matrix interactions, supporting the development and use of complementary approaches to evaluate phage activity against surface-associated bacterial growth.

## Discussion

The increasing global interest in bacteriophages as a therapeutic solution to the escalating antimicrobial resistance crisis has spurred extensive phage isolation efforts worldwide. While this renewed enthusiasm has substantially expanded known phage diversity, a persistent bottleneck remains: the majority of isolates never reach clinical application. One contributor to this disconnect is the heterogeneity of *in vitro* testing methodologies, which often fail to adequately recapitulate the physiological conditions encountered during infections. Susceptibility *in vitro* does not guarantee effective treatment *in situ*. For antibiotics, this dissociation is well documented in biofilm-associated infections, where isolates classified as susceptible by standard methods may fail to respond to therapy (Ciofu et al., 2022). This may apply to phages as well. Conventional antibiotic susceptibility testing is performed under standardised planktonic conditions. For antibiotics, however, these methods and their interpretive categories have been validated against clinical outcome data, providing a benchmark that phage testing currently lacks. The argument developed in our study is not that planktonic assays are inappropriate, but that they sample a limited range of the growth states in which phages are expected to be therapeutically effective.

Traditional phage techniques utilise double-agar overlay (DAO) as the method of choice for both passaging and isolation. Although convenient and widely used, this semi-solid medium preferentially selects phages that efficiently infect actively proliferating planktonic bacteria. However, many clinically relevant infections, including those caused by *K. pneumoniae*, persist as surface-associated, biofilm-forming communities, with the notable exception of bloodstream infections. This challenge is further compounded by limited comparability of results across studies due to differing assessment criteria, underscoring the need for standardization in phage evaluation approaches. For antibiotics, susceptibility methods and interpretive categories are anchored in clinical outcome data, whereas comparable scoring is not yet available for phages. This means that phage testing must currently rely on models chosen for their ability to represent infection-relevant growth states, rather than on thresholds with established predictive value.

Standardized phage testing fulfills two important, yet largely unaddressed, requirements. First, it facilitates comparability of results across research groups by establishing uniform criteria, thereby supporting collaborative development. Secondly, and more importantly, it enables a more informed interpretation of *in vitro* findings in the context of infection-relevant growth conditions, helping to streamline resource-intensive preclinical development. Our three stage screening pipeline is intended as an upstream filter to rapidly identify phage candidates active under biofilm-like conditions from large libraries, prior to investment in more complex assays such as microcalorimetry, advanced biofilm models or *in vivo* testing. Subsequent *in vivo* assays are required to determine whether antibacterial activity translates into protection against infection, using preclinical models such as *Galleria melonella* (Seed and Dennis, 2009) or *Caenorhabditis elegans* (Manohar et al., 2022). While the present study focused on mono-species *K. pneumoniae* systems, the framework can be extended to other capsulated pathogens such as *Acinetobacter baumannii* (data not shown), as well as to more complex scenarios including polymicrobial biofilms or phage cocktails. However, systematic evaluation of such systems was beyond the scope of this study and will require dedicated investigation.

Complementary to recent biofilm directed evolution approaches that optimize a limited number of phages against defined *Pseudomonas aeruginosa* biofilms, our pipeline addresses the preceding step of rapidly phenotyping large phage collections to identify candidates suitable for such optimization and subsequent evaluation (Kunisch et al., 2024). In contrast to conventional crystal violet biofilm assays, which provide semi quantitative biomass estimates but require multi step handling and often show substantial variability, our approach offers a rapid and straightforward screening strategy to prioritize candidates for more detailed analysis (Merritt et al., 2005; Wilson et al., 2017; Allkja et al., 2021; Manohar et al., 2024b).

To illustrate the practical relevance of our pipeline, we evaluated 81 phages from our *K. pneumoniae* collection. While all 81 phages exhibit lytic activity under planktonic conditions, only 35 of 81 (43%) retained activity across all three growth states. This pronounced reduction is consistent with previous reports demonstrating that phage activity is strongly dependent on bacterial growth state and that planktonic assays can overestimate performance under biofilm-like and matrix-associated conditions (Meneses et al., 2023). Previous studies in catheter associated models have similarly shown that phages are often more effective at preventing biofilm formation than at disrupting established biofilms (Townsend et al., 2020). Although a direct *in vitro - in vivo* correlation cannot be assumed, the observed loss of activity in stage 3 indicates that phages effective under planktonic conditions may not retain activity under matrix-rich, surface associated growth, whereas those that do remain active represent candidates for further evaluation in more advanced models.

In stage 3, the appearance of visible clearing within 20 minutes of spotting at room temperature is unlikely to correlate with the completion of a phage replication cycle. This observed rapid matrix degradation and formation of visible clearing zones may be mediated by enzymes present on the phage, such as capsule- and biofilm-degrading depolymerases, although the visual observations alone do not establish the mechanism. Support for this hypothesis is the fact that no phage amplification was detected in stage 3. On the contrary, we observed a decline in quantified recoverable infectious titres from the initially applied phage solution. This decrease in phage numbers can be explained by inactivation of infectious particles through phage adsorption and genome delivery without subsequent production of progeny, as host cells were inactivated by chloroform as part of the protocol. The lack of replication of phages in cells in the mature matrix could be explained by low metabolic activity of host cells, and/or their limited penetration through the matrix. Notably, some of the ten phages tested lacked visible halos yet still cleared established bacterial growth. Thus, although earlier experiments indicated that phages without halos were less likely to produce clearing, halo absence did not preclude this activity. Halo formation may therefore be a useful screening indicator, but its absence should not be treated as definitive evidence that a phage cannot promote slime removal.

In addition to the overall reduction in phage efficacy across screening stages, our data revealed strain-dependent differences that are not apparent in planktonic assays alone. For example, phage p106 displayed broad host range under planktonic conditions, infecting multiple *K. pneumoniae* strains of different K-serotypes, corresponding to different CPS biogenesis cassettes. However, under surface-associated conditions, it showed a substantial reduction in host range against non-K2 strains (Supplementary Table 2). These observations indicate that host range is not binary and that activity observed under planktonic conditions may overestimate effectiveness against surface-associated bacterial populations. Importantly, such differences become apparent only when biofilm-like growth states are incorporated into screening workflows.

As with any *in vitro* system, this pipeline has inherent limitations. It does not capture key aspects of *in vivo* infections, including host immune response, fluctuating nutrient availability, or the effects of blood flow and tissue perfusion, all of which may influence phage’s therapeutic efficacy. Moreover, the pipeline focuses on single-species *K. pneumoniae* infections, whereas clinical, particularly chronic infections often manifest as polymicrobial communities which can alter phage-host dynamics. For example, the effects of phage-antimicrobial combinations against *Pseudomonas aeruginosa-Candida* biofilms have been shown to depend on both biofilm age and community composition, highlighting additional variables that should be considered during downstream evaluation (Manohar et al., 2024a). While the pipeline reduces screening burden, and increases the likelihood of identifying clinically relevant phages, it does not establish therapeutic suitability on its own. Accordingly, the pipeline should be viewed as an intermediate step between conventional planktonic assays and *in vivo* models, rather than a replacement for the latter.

As the assay is purely visual, giving the operator a binary readout on a slime-producing bacterial lawn, we cannot distinguish clearing caused by enzymatic activity from that caused by productive infection, or a combination of both. The assay consequently identifies a clearing phenotype rather than its underlying mechanism.

In addition to the agar-based pipeline, we evaluated a subset of strain–phage pairs using 96 well microtiter biofilm assays with CV and resazurin readouts on pre-formed 48 h biofilms. Consistent with previous reports, we observed considerable variability in both CV and resazurin measurements and only modest, heterogeneous changes following phage treatment. When stratified by stage 3 activity in the agar-based assay, values for phages with and without activity overlapped extensively with their respective bacterial controls and with each other. Thus, this experimental approach did not reveal a clear quantitative separation between phage groups.

The absence of correlation between CV, resazurin and our agar-based assays highlights that these methods capture distinct aspects of phage-mediated activity. CV quantifies total retained biomass, including cells and extracellular material, on an abiotic surface, whereas resazurin reports only metabolic activity; both provide measurements integrated across an entire well. In contrast, the agar-based assay detects a highly localised visual change in an established bacterial lawn. These differences could be particularly relevant for elucidating depolymerase activity, which may promote matrix degradation without a corresponding reduction in bacterial metabolism. Conversely, productive phage infection may suppress metabolic activity without necessarily removing retained biomass. Therefore, agreement between these assays should not necessarily be expected because their readouts cannot be directly compared without considering the underlying biological processes. Rather than assigning one assay greater importance, the selection should be guided by the specific endpoint of interest. Together, these methods offer complementary evidence of biomass retention, metabolic activity and localised matrix degradation.

Importantly, the distinction between mucoid growth and biofilm biomass may have clinical relevance. Hu et al. (2020) described mucoid *Acinetobacter baumannii* isolates from hospitalised patients with substantially thicker capsules, but no corresponding increase in CV-measured biofilm formation, and discussed the potential relevance of mucoid phenotypes to persistent infections (Hu et al., 2020). These observations suggest that biofilm biomass alone may not adequately represent all bacterial phenotypes relevant to prolonged infection. By assessing phage activity against established, slime-producing lawns, our assay may therefore capture an additional clinically relevant growth phenotype that is not adequately represented by conventional microtiter plastic-attached biofilm assays. In the agar assay, bacteria first allowed to establish a mature, mucoid lawn before phage application, and the observed degradation activity directly reflects the ability of phages to act on pre-established, slime-rich, surface-associated growth.

In conclusion, conventional phage screening approaches are often biased toward phages effective against planktonic bacteria. As illustrated by our *K. pneumoniae* phage library, 46 of 81 (57%) phages did not produce detectable clearing of mature, mucoid lawns, indicating that activity under planktonic conditions does not predict activity against established surface-associated growth. With increasing interest in phage therapy, standardized screening approaches are essential to improve prioritization of candidates from large phage libraries. Establishing a standardised phage-selection framework would require prospective validation against clinical outcomes, which the present study does not provide. The pipeline described here is intended as a practical step toward that goal: it identifies, before more complex testing, phages whose activity is retained against established surface-associated growth.

## Author Contributions

**Conceptualization**: ZS, SL, BL. **Methodology**: ZS, SL, BL, TB, HM. **Investigation**: ZS, TB, HM. **Formal analysis**: ZS, TB, HM. **Visualization**: ZS. **Supervision**: SL, BL. **Writing – original draft**: SL. **Writing – review & editing**: ZS, TB, HM SL, BL. All authors read and approved the final manuscript.

## Acknowledgments

We thank Dr. Jean-Paul Pirnay (Queen Astrid Military Hospital, Brussels, Belgium) for his valuable comments and feedback on the manuscript.

## Ethics declarations

Not applicable.

## Transparency declarations

None to declare.

